# TRACE integrates spatial and single-cell transcriptomics to resolve cellular composition and tissue organization

**DOI:** 10.64898/2026.11.28.768767

**Authors:** Muhtasim Noor Alif, Ayesha A. Malik, Jingxuan Zhang, Qian Li, Wei Zhang

**Affiliations:** Department of Computer Science, University of Central Florida, Orlando, FL 32816, United States; Department of Biostatistics, St. Jude Children’s Research Hospital, Memphis, TN 38105, United States

## Abstract

Spatial transcriptomics reveals tissue organization, yet estimating underlying cellular mixtures remains challenging due to molecular heterogeneity and spatial complexity. We introduce TRACE (*T*issue-aware *R*eference-*A*nchored *C*omposition Estimation), a semi-supervised framework integrating single-cell RNA-seq references with spatial transcriptomics through graph-based variational representation learning. TRACE jointly represents real spatial spots and reference-derived pseudo-spots in a shared graph that combines spatial relationships and transcriptional similarities to support the transfer of cell-type information. A variational graph encoder learns spatially informed representations, while a simplex-constrained decoder estimates cell-type proportions. Training combines pseudo-spot supervision, reference-guided expression reconstruction, KL and entropy regularizations to encourage biologically consistent predictions. Across mouse embryo benchmarks, TRACE demonstrates superior compositional accuracy, distributional fidelity, and cell-type support recovery compared with competing methods. In human colorectal cancer, it identifies major malignant and nonmalignant populations while capturing additional cellular signals beyond dominant-label assignments, supported by high-resolution annotations and measured marker programs. In mouse olfactory bulb, TRACE recovers anatomical compartments, spatial relationships, and associated transcriptional programs. These findings establish TRACE as an effective framework for cellular composition estimation and biologically interpretable characterization of spatial tissue organization.

## 1 Introduction

The spatial organization of cellular populations is fundamental to tissue architecture and function, with local cellular neighborhoods and transcriptional patterns contributing to biological processes in development and disease (Moses and Pachter 2022; Walker et al. 2022). Spatial transcriptomics deconvolution aims to resolve the cellular mixtures underlying spatially indexed gene expression measurements. Existing reference-guided methods vary in how they incorporate spatial information during inference. Methods such as cell2location (Kleshchevnikov et al. 2022), RCTD (Cable et al. 2022), Stereoscope (Andersson et al. 2020), SPOTlight(Elosua-Bayes et al. 2021) and DestVI (Lopez et al. 2022) primarily infer cellular composition from the expression profile of each spatial location in relation to a reference single-cell RNA-seq (scRNA-seq) dataset, without explicitly modeling spatial coordinates or local neighborhood connectivity. These approaches are powerful and flexible, particularly when high-quality and well-matched single-cell references are available, but they may not fully exploit spatially structured information such as tissue continuity, local cellular neighborhoods, gradients, and region-specific organization. Consequently, the appropriate deconvolution strategy depends not only on reference quality and platform resolution, but also on tissue complexity and whether the objective is accurate spot-level composition estimation or recovery of spatially organized cellular structure (Li et al. 2023; Sang-Aram et al. 2024).

Spatially aware approaches instead incorporate physical coordinates, neighborhood relationships, spatial priors, imaging information, or graph structure into the deconvolution process. By combining molecular similarity with spatial context, these methods can borrow information across neighboring locations and produce more spatially coherent estimates, particularly for noisy or relatively low-resolution measurements. Methods such as CARD (Ma and Zhou 2022), together with graph-based frameworks including STdGCN (Li and Luo 2024) and GraphST (Long et al. 2023), illustrate complementary strategies for incorporating spatial context into cell-type inference. However, spatial regularization also introduces a potential trade-off: excessive information sharing between neighboring locations can oversmooth sharp anatomical boundaries or propagate incorrect cell-type assignments across adjacent but biologically distinct niches. Effective spatial deconvolution therefore requires a balance between reference-guided molecular evidence and local tissue organization.

Accurate cell-type proportions alone are also insufficient for biological interpretation. Deconvolution outputs are model-derived estimates whose reliability depends on reference coverage, cell-type definitions, cross-dataset expression differences, and assumptions about cellular mixtures. These limitations become particularly important when the reference and spatial samples are generated independently, when malignant or microenvironmental populations exhibit substantial heterogeneity, or when rare cellular states occupy small spatial niches. Downstream interpretation should therefore remain anchored to the measured spatial expression data and tissue organization rather than treating predicted compositions or reconstructed expression as directly observed ground truth. A useful spatial deconvolution framework should not only estimate cellular composition accurately, but also maintain consistency with observed gene expression and enable inferred spatial compartments to be evaluated through complementary molecular and anatomical evidence (Kurogi et al. 2026).

To address these challenges, we propose TRACE (*T*issue-aware *R*eference-*A*nchored *C*omposition *E*stimation), a semi-supervised spatial deconvolution framework that integrates reference single-cell transcriptomics with spatial transcriptomics through graph-based variational representation learning. Rather than relying solely on individual spatial expression profiles, TRACE uses reference-derived mixtures as supervised anchors to guide cellular composition estimation. Annotated single cells are aggregated into pseudo-spots, establishing a correspondence between mixed expression patterns and known cell-type proportions. These synthetic observations are connected with measured tissue spots through a unified graph that preserves local spatial neighborhoods and captures molecular similarities both within and between the two sets of observations. Through graph-based message passing, a variational encoder learns representations informed by tissue context and reference-derived cellular information. The resulting latent representations are decoded into normalized cell-type proportions, which are subsequently combined with a fixed dictionary of reference expression signatures to reconstruct gene-expression profiles. This reconstruction provides an additional molecular constraint on the inferred compositions, linking cellular estimates to the observed transcriptional measurements. This design jointly couples pseudo-spot supervision, spatial context, and expression reconstruction, thereby encouraging inferred cellular compositions to remain both spatially coherent and consistent with the observed molecular signal.

We benchmark TRACE on three datasets derived from the seqFISH mouse embryo dataset in the Spatial Mouse Atlas (SMA), for which spot-level cell-type compositions are known, and compare it with CARD (Ma and Zhou 2022), RCTD (Cable et al. 2022), Stereoscope (Andersson et al. 2020), Tangram (Biancalani et al. 2021), NODE (Wang et al. 2025), and STged (Tu et al. 2025). Performance is evaluated from complementary perspectives, including direct proportion accuracy, spot-level distributional fidelity, mixture structure, global compositional consistency, cell-type-wise accuracy, and recovery of the cell types present within each spot. We further investigate the biological utility of TRACE in human colorectal cancer and mouse olfactory bulb spatial transcriptomics datasets. In colorectal cancer, we assess the recovery and spatial localization of major and secondary malignant and tumor-microenvironment populations using Visium HD data and high-resolution cellular annotations. In the olfactory bulb, we examine whether TRACE-derived spatial organization is supported by anatomical compartments, inter-domain topology, domain-specific transcriptional programs, interpretable cellular compositions and gene–cell-type marker associations. Together, these analyses evaluate TRACE not only as a method for accurate reference-guided spatial deconvolution, but also as a framework for deriving biologically interpretable cellular organization from spatial transcriptomics data.

## 2 Results

### 2.1 Overview of the Method

TRACE is a semi-supervised framework for estimating cellular compositions and characterizing spatial tissue organization (Figure 1). The framework takes spatial gene-expression measurements, spot coordinates, and an annotated single-cell RNA-seq reference as inputs. After harmonizing the gene sets, reference cells are aggregated into pseudo-spots with known cell-type compositions. These synthetic mixtures provide supervised anchors, while the real spatial spots constitute the unlabeled target domain. Jointly modeling both sets of observations enables reference-derived cellular information to guide composition estimation in the spatial tissue.

**Figure 1:**
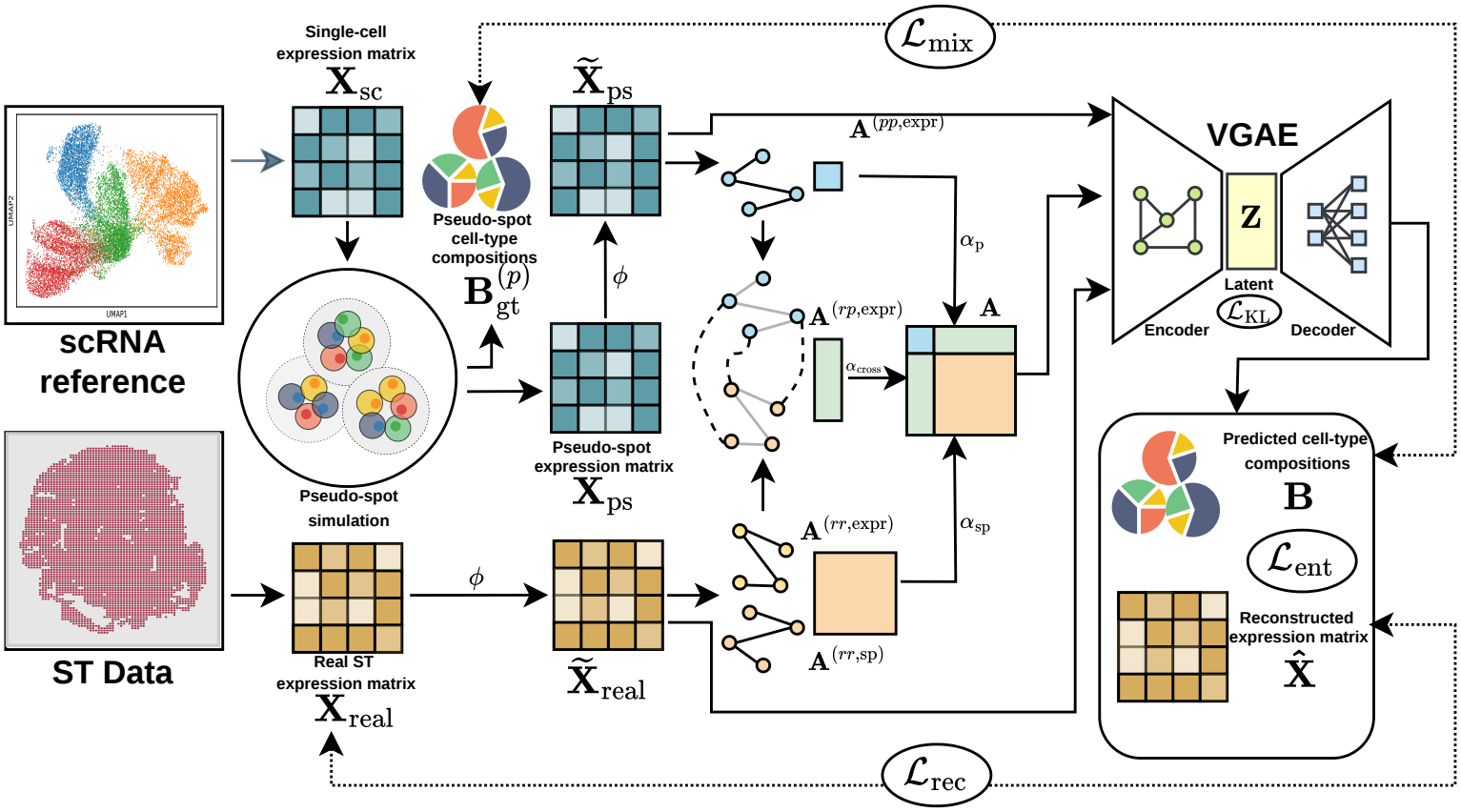
Overview of the TRACE framework. Annotated scRNA-seq reference cells are aggregated into pseudo-spots with known cell-type compositions and jointly modeled with real spatial transcriptomics spots. Spatial proximity and transcriptional similarity define a joint graph connecting real and pseudo-spots. A variational graph autoencoder learns shared latent representations, while a composition decoder estimates cell-type proportions. Training is guided by pseudo-spot composition supervision, reference-based gene-expression reconstruction, KL and entropy regularizations.

Real spots and pseudo-spots are mapped into a common feature space and connected through a joint graph that combines complementary relationships. Spatial proximity connects neighboring real spots, expression similarity captures transcriptional relationships within the real and pseudo-spot domains, and cross-domain connections link real spots to molecularly similar pseudo-spots. A variational graph encoder integrates these relationships to learn stochastic latent representations informed by both expression profiles and graph neighborhoods.

A composition decoder maps each latent representation to a cell-type proportion vector using a temperature-scaled softmax, ensuring nonnegative entries that sum to one. The predicted compositions are coupled to a fixed cell-type expression basis obtained by averaging reference expression profiles within each annotated population. This formulation links the inferred compositions to gene-expression space and encourages compatibility with the observed molecular profiles.

Training combines four objectives: expression reconstruction, Jensen–Shannon divergence between predicted and known pseudo-spot compositions, entropy regularization of the predicted proportions, and a Kullback–Leibler (KL) regularization term. These objectives respectively encourage molecular consistency, provide explicit composition supervision, discourage unnecessarily diffuse assignments, and regularize the learned latent distributions. Through joint optimization, the framework transfers reference-derived mixture information to spatial observations while incorporating local tissue context. The resulting real-spot composition estimates support downstream analyses of cellular distributions, regional organization, and cell-type-associated transcriptional programs.

### 2.2 Datasets

We used five spatial transcriptomics datasets in this study. For quantitative benchmarking, we used three datasets derived from the Spatial Mouse Atlas seqFISH mouse embryo atlas, denoted as SMA-ME1, SMA-ME2, and SMA-ME3 (Lohoff et al. 2022). The original atlas profiles early mouse embryos during organogenesis using a targeted 351-gene seqFISH panel. SMA-ME1 was constructed from the complete set of quality-controlled seqFISH cells by spatially aggregating neighboring cells into pseudo-spots, resulting in 3,875 spots, 351 genes, and 23 cell types. SMA-ME2 and SMA-ME3 correspond to the z2 sections of embryos 2 and 3, respectively, and were generated using section-specific spatial aggregation following the STEM benchmarking procedure (Hao et al. 2024). After preprocessing, SMA-ME2 contained 504 spots, 351 genes, and 21 cell types, whereas SMA-ME3 contained 521 spots, 351 genes, and 23 cell types. These datasets provide known spot-level cell-type compositions because the pseudo-spots were constructed directly from annotated single-cell-resolution seqFISH measurements.

For biological validation, we used two additional real-world datasets. The human colorectal cancer (CRC) dataset consisted of a 10x Genomics Visium HD spatial-transcriptomics section and an independently prepared single-cell reference. The spatial dataset was generated from an FFPE sigmoid colon cancer section using the Visium HD Spatial Gene Expression platform with Visium CytAssist and processed using Space Ranger v3.0 (Oliveira et al. 2025). We analyzed the data at 16 *×* 16 *µ*m bin resolution; after retaining tissue-associated bins and matching genes with the single-cell reference, the processed spatial matrix contained 137,051 bins and 17,380 genes. The single-cell reference contained 226,856 curated CRC cells spanning 38 annotated epithelial, tumor, lymphoid, myeloid, stromal, and vascular populations, with the same 17,380 genes retained after gene matching. For model training, proportionally stratified subsets of 50,000 reference cells and 25,000 spatial bins were sampled per run, and predictions were evaluated across multiple independent random-seed runs.

The Mouse Olfactory Bulb (MOB) dataset was generated using the 10x Genomics Visium Spatial Gene Expression platform and comprises an adult mouse olfactory bulb tissue section (10x Genomics 2022). After retaining tissue-associated spots and intersecting genes with the single-cell reference, the processed spatial dataset contained 1,185 spots and 17,447 genes. An independent scRNA-seq reference was obtained from GSE121891 (Tepe et al. 2018), which profiles adult mouse olfactory bulb cell populations across neuronal and non-neuronal lineages. After quality control, normalization, and gene matching, the reference contained 51,426 cells, 17,447 shared genes, and 38 annotated cell populations. The Visium section and scRNA-seq reference were generated in separate experiments and donors, providing an unmatched cross-study reference for evaluating cell-type deconvolution in real tissue.

### 2.3 Benchmarking Against Classical and Recent Deconvolution Baselines

We compared TRACE with four well-established cell-type proportion estimation baselines, CARD (Ma and Zhou 2022), RCTD (Cable et al. 2022), Stereoscope (Andersson et al. 2020), and Tangram (Biancalani et al. 2021), together with two more recent methods, NODE (Wang et al. 2025) and STged (Tu et al. 2025), across three Spatial Mouse Atlas mouse embryo seqFISH benchmarks: SMA-ME1, SMA-ME2, and SMA-ME3. Figure 2 summarizes the core evaluation metrics, which assess performance from complementary perspectives, including direct numerical accuracy, spot-level distribution matching, mixture-structure recovery, global compositional consistency, cell-type-wise accuracy, and support recovery. For MAE, JSD, Hellinger, EntropyAbs and DominanceProfileL1, lower values indicate better performance, whereas for CCC, SupportF1, SupportJaccard, and SupportPrecision, higher values are preferred. Detailed mathematical definitions for these metrics are provided in the Supplement.

**Figure 2:**
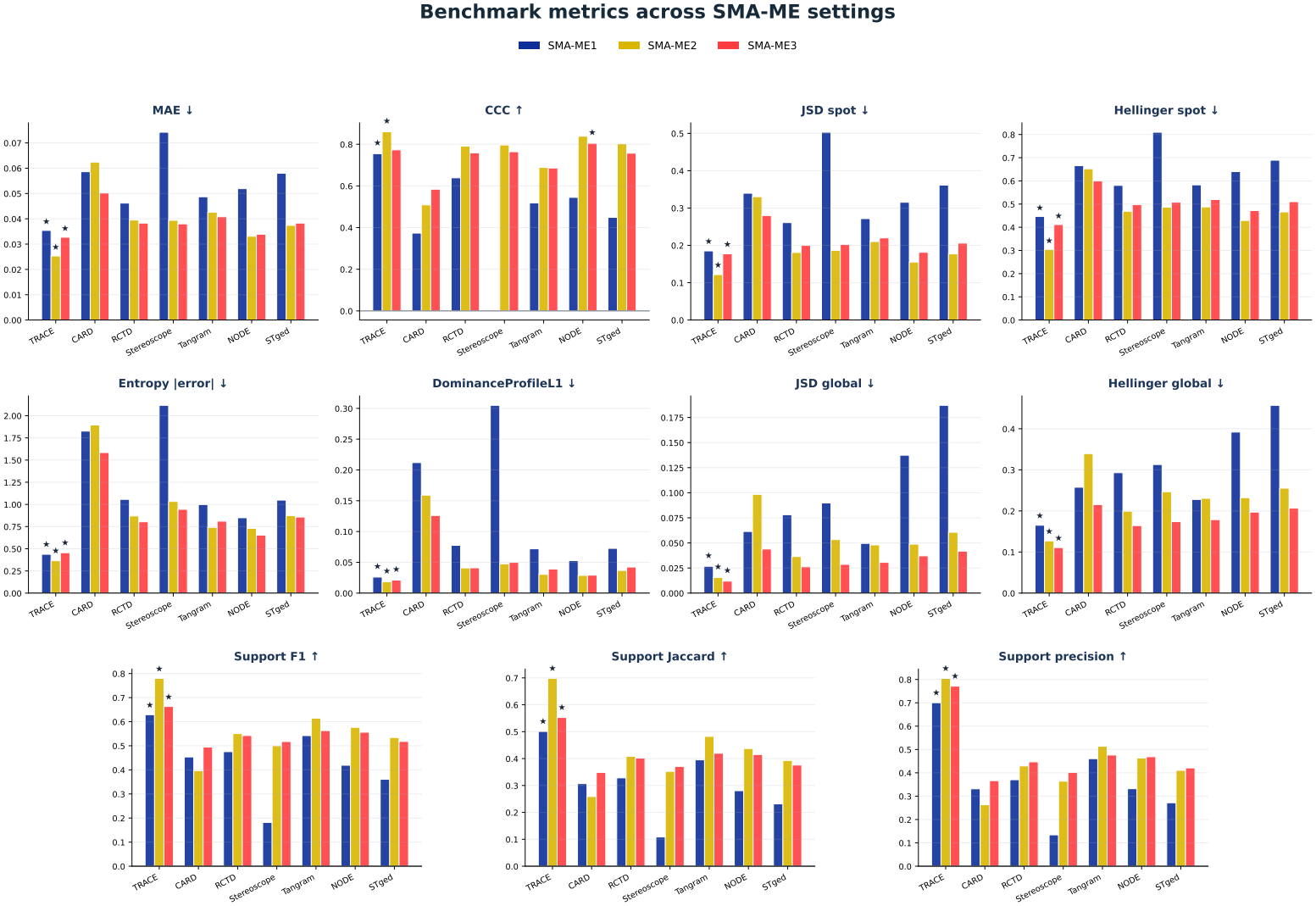
Benchmark performance across the three Spatial Mouse Atlas mouse embryo settings (SMA-ME1, SMA-ME2, and SMA-ME3). Methods are compared using MAE, concordance correlation coefficient (CCC), Jensen–Shannon divergence (JSD), Hellinger distance, entropy error, dominance-profile L1 error, and support-recovery metrics. Downward arrows indicate metrics for which lower values are better, whereas upward arrows indicate metrics for which higher values are better. Asterisks denote the best-performing result for each SMA-ME setting and metric.

#### 2.3.1 Direct spot-level accuracy and local distribution fidelity

Figure 2 demonstrates that TRACE achieves the strongest overall performance in direct spot-level proportion estimation. It attains the lowest MAE across SMA-ME1, SMA-ME2, and SMA-ME3, indicating that its predicted cell-type proportions are numerically closest to the reference. This accuracy is further supported by CCC, which evaluates agreement by combining correlation and calibration. TRACE achieves the highest CCC on SMA-ME1 and SMA-ME2, while ranking second on SMA-ME3, where NODE performs best. Among the competing methods, RCTD ranks second in MAE and CCC on SMA-ME1, whereas NODE is the closest competitor on SMA-ME2 and SMA-ME3 for MAE. The superior numerical accuracy of TRACE is also reflected in the spot-level distribution metrics, JSD_spot_ and Hellinger_spot_, where it consistently achieves the lowest values across all three datasets. RCTD provides the closest results on SMA-ME1, while NODE ranks second on SMA-ME2 and SMA-ME3. Because these distribution metrics compare complete predicted and reference composition vectors, the lower divergences demonstrate that TRACE more faithfully reconstructs the full within-spot cellular mixture rather than only its dominant populations.

#### 2.3.2 Mixture structure and section-level composition

Beyond numerical accuracy, effective cell-type proportion estimation requires preserving the structural characteristics of cellular mixtures. EntropyAbs evaluates differences in mixture heterogeneity, distinguishing mixtures dominated by a few cell types from those containing more evenly distributed populations. Dominance-profile L1 measures discrepancies in the relative prominence of dominant cell-type components. As shown in Figure 2, TRACE achieves the lowest errors for both metrics across SMA-ME1, SMA-ME2, and SMA-ME3, demonstrating its ability to preserve mixture heterogeneity and dominance patterns. NODE consistently ranks second on these structure-sensitive metrics, although TRACE maintains a clear advantage. This consistency also extends to tissue-level cellular composition. TRACE achieves the lowest JSD_global_ and Hellinger_global_ across all three datasets, indicating that its aggregated cell-type proportions most closely match the reference tissue composition. Tangram is the strongest alternative for global composition matching on SMA-ME1, whereas RCTD ranks second for both metrics on SMA-ME2 and SMA-ME3. These results demonstrate that TRACE maintains compositional fidelity at both the individual-spot and whole-section levels.

#### 2.3.3 Support recovery

TRACE demonstrates a consistent advantage in recovering the cell types present within individual spots. It achieves the highest SupportF1, SupportJaccard, and SupportPrecision across all three datasets, indicating more accurate recovery of the reference cell-type support sets. SupportF1 and SupportJaccard measure agreement between predicted and true cell-type presence, while SupportPrecision assesses the proportion of predicted cell types that are genuinely present. The consistently higher precision of TRACE indicates fewer spurious cell-type assignments, contributing to more selective and compositionally faithful predictions. Tangram remains the strongest alternative across all three support-recovery metrics and datasets, while NODE is generally more competitive in numerical accuracy and mixture-structure preservation.

Taken together, Figure 2 demonstrates a consistent performance advantage for TRACE across the three benchmarks. It ranks first in 32 of the 33 dataset-metric comparisons, with the only exception being CCC on SMA-ME3, where NODE ranks first and TRACE remains second. Importantly, the observed improvements extend beyond direct proportion estimation to the recovery of complete spot-level distributions, mixture heterogeneity, global tissue composition, and cell-type support. Although individual baselines remain competitive for particular metrics, including RCTD for local accuracy on SMA-ME1, NODE for mixture-structure preservation, and Tangram for support recovery, none achieves comparable consistency across the full evaluation. The quantitative results are further supported by the cell-type composition maps on SMA-ME3 (Figure 3), where TRACE predictions more closely follow the reference spatial organization and preserve clearer local composition patterns than competing methods. Overall, these findings establish TRACE as a consistently accurate and compositionally faithful method for spatial cell-type proportion estimation.

**Figure 3:**
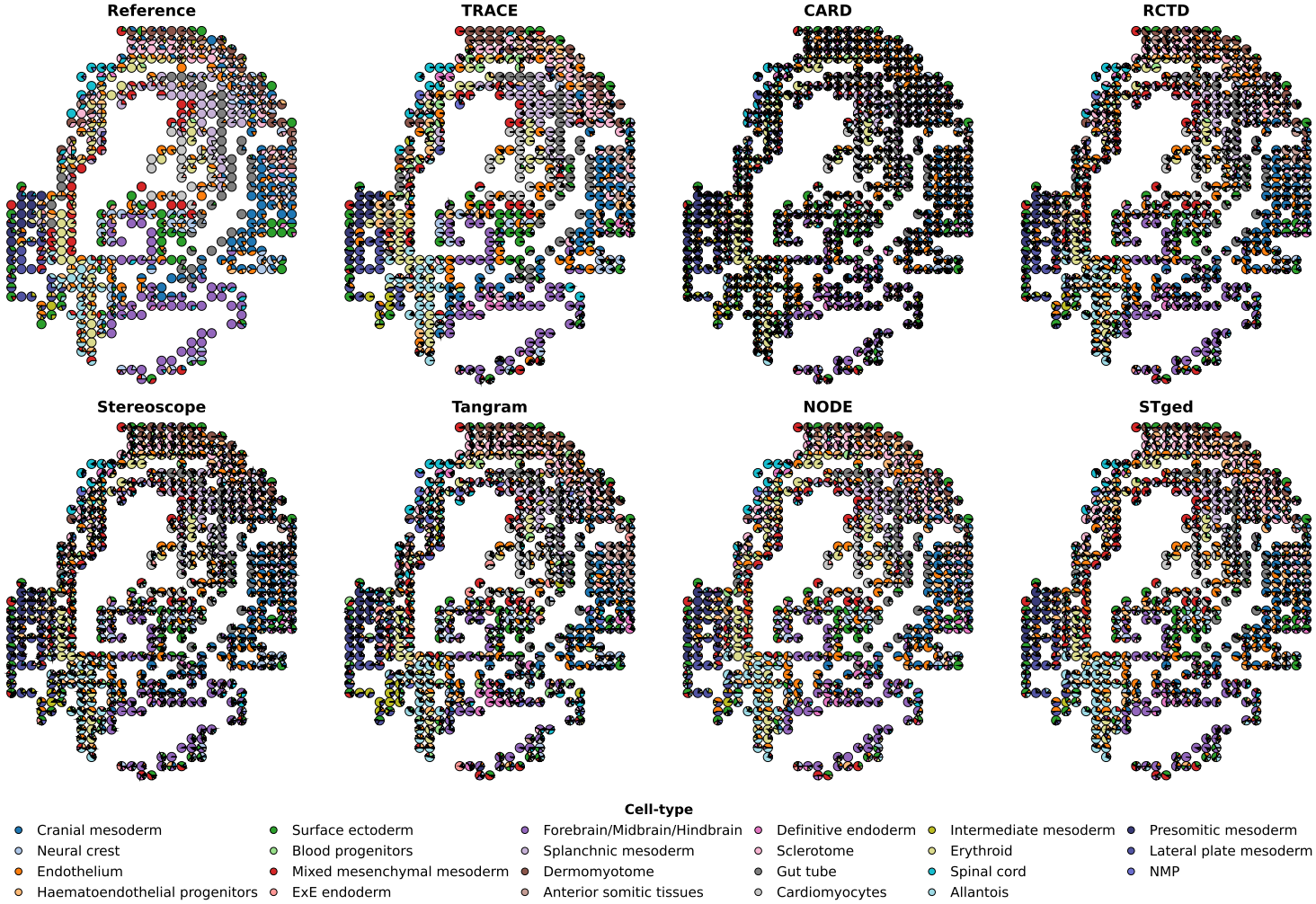
Qualitative comparison of spot-level cell-type composition maps on the SMA-ME3 dataset. Reference compositions and predictions from competing methods are shown as pie charts for cell types. TRACE more closely follows the spatial organization of the reference tissue and preserves clearer local composition structure than the competing baselines.

### 2.4 Human Colorectal Cancer

We applied TRACE to a human colorectal cancer (CRC) section profiled by Visium HD, using expression measurements aggregated into 16 *×* 16 *µ*m bins and a single-cell RNA-sequencing reference comprising 226,856 cells across 38 annotated cellular subpopulations. For spatial evaluation, STHD-derived cell-type annotations (Sun and Zhang 2025) at 2 *×* 2 *µ*m resolution were aggregated into corresponding 16 *µ*m bins, with reference compositions defined by the fractions of non-ambiguous child bins assigned to each population. TRACE consensus compositions were obtained by averaging predictions across runs observing each location, with dominant labels assigned to the largest mean fraction. Quantitative comparisons used 32,560 matched bins with more than 400 raw UMIs, sufficient reference annotation quality, and predictions from at least two of six runs. Figure 4a,b compares the dominant cell-type maps from the STHD reference and TRACE predictions, respectively, while Figure 4c illustrates within-bin cellular compositions from a representative TRACE run.

**Figure 4:**
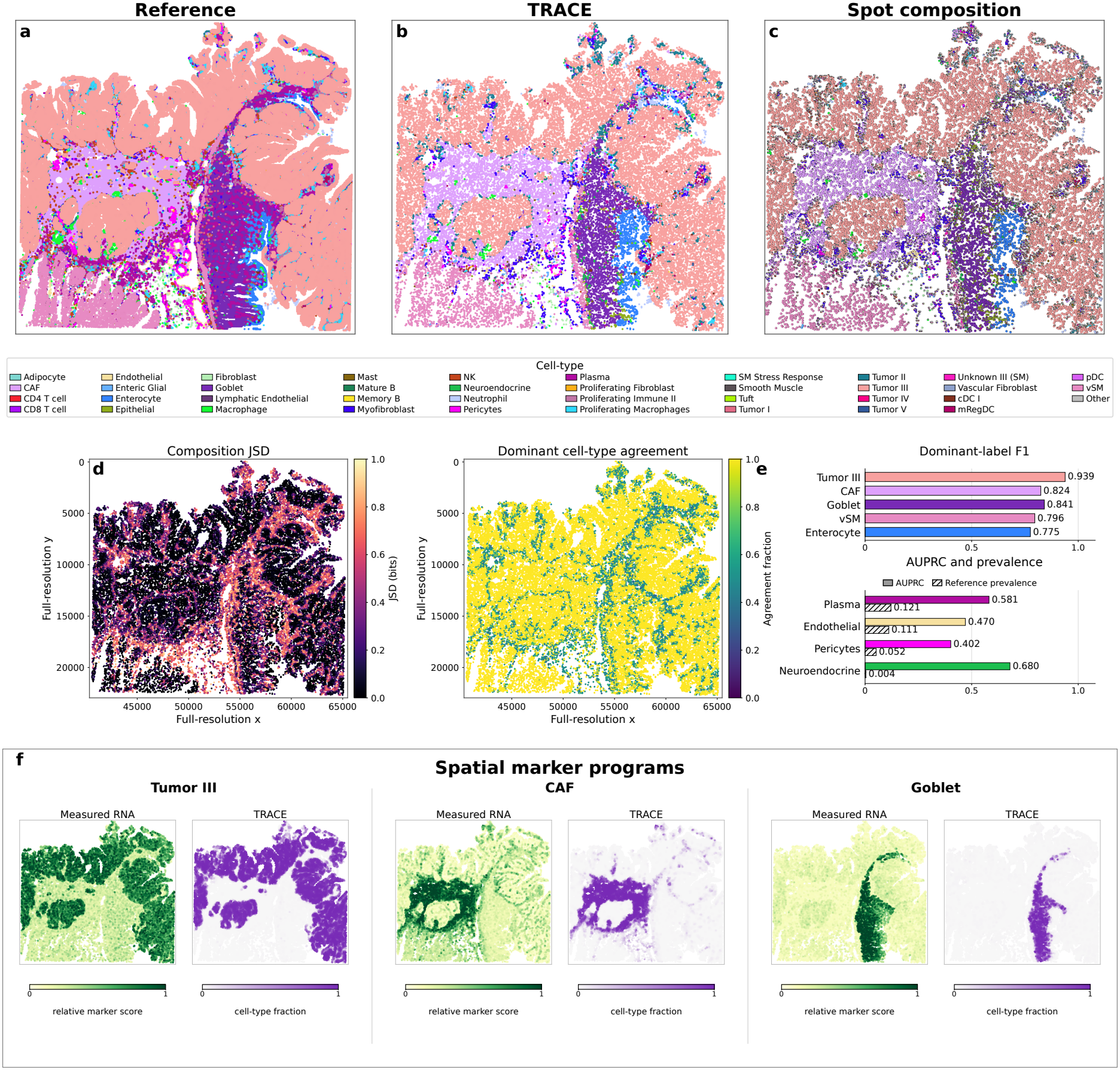
TRACE recovers major cellular compartments and additional cell-type signals in human colorectal cancer. **(a)** Dominant reference cell types from STHD annotations aggregated from 2 to 16 *µ*m bins. **(b)** Dominant TRACE cell types from across-run consensus proportions. **(c)** Within-bin cellular compositions from an illustrative run. **(d)** TRACE–reference compositional JSD (left) and cross-run dominant-label agreement (right), measuring prediction consistency. **(e)** Dominant-label F1 scores for five well-recovered populations covering 77.3% of reference-dominant bins (top), and AUPRC for Plasma, Endothelial, Pericytes, and Neuroendocrine compared with their reference-positive prevalences (bottom). **(f)** Measured 20-gene marker programs and TRACE-predicted proportions for Tumor III, CAF, and Goblet; marker scores are scaled to 0–1 for visualization. Quantitative evaluations use 32,560 matched bins passing expression and reference quality control.

#### 2.4.1 TRACE demonstrates spatial concordance and cross-run consistency

We evaluated the agreement between TRACE predictions and STHD-derived reference compositions across the matched spatial locations. Predicted and reference dominant labels agreed in 76.2% of bins (95% spatial-block bootstrap confidence interval [CI], 74.5–78.0%). Comparison of the complete cell-type compositions yielded a mean Jensen–Shannon divergence (JSD) of 0.245 bits, with low divergence across several broad compartments and larger discrepancies in heterogeneous regions (Figure 4d, left).

To assess prediction stability, we examined the fraction of available runs selecting the most common dominant cell type at each location (Figure 4d, right). Regions of lower cross-run agreement generally coincided with higher compositional divergence from the reference. At locations where all available runs agreed on the dominant cell type, TRACE consensus labels matched the reference in 87.3% of bins, compared with 36.4% where runs disagreed. This association indicates that cross-run consistency provides a useful indicator of reference concordance, although agreement between runs does not itself establish correctness.

#### 2.4.2 TRACE recovers major malignant and nonmalignant compartments

TRACE preserved the broad cellular organization observed in the reference, recovering the predominant Tumor III regions across the upper and right portions of the section and a cancer-associated fibroblast (CAF)-rich compartment extending through the central-left tissue. Predictions also localized a vascular smooth muscle (vSM)-rich compartment in the lower-left region and an elongated Goblet-enriched domain toward the lower center-right. These spatial patterns demonstrate that TRACE distinguished organized malignant, stromal, and nonmalignant epithelial compartments rather than uniformly assigning the predominant tumor state.

Quantitative evaluation further supported the recovery of these major populations (Figure 4e). TRACE achieved dominant-label F1 scores of 0.939 for Tumor III, 0.824 for CAF, 0.841 for Goblet, 0.796 for vSM, and 0.775 for Enterocyte. Notably, vSM and Enterocyte exhibited dominant-label recalls of approximately 96%, indicating that TRACE identified most reference-dominant locations associated with these populations. Together, these five cell types accounted for 77.3% of reference-dominant bins in the matched evaluation set. These findings demonstrate strong recovery of the principal cellular compartments representing the majority of the evaluated tissue.

#### 2.4.3 TRACE captures additional cell-type signals beyond dominant labels

Beyond the predominant compartments, we investigated whether TRACE retained spatial information associated with additional cellular populations through its continuous fraction estimates. For each cell type, bins with nonzero STHD reference fractions were considered positive, and average precision (AUPRC) was computed using TRACE-predicted fractions as ranking scores. This evaluation captures cell-type-associated spatial signals that may not be reflected in dominant-label assignments.

TRACE demonstrated meaningful spatial discrimination for Plasma, Endothelial, and Pericytes (Figure 4e), achieving AUPRC values of 0.581, 0.470, and 0.402, respectively. These values substantially exceeded the corresponding reference-positive prevalences of 0.121, 0.111, and 0.052, which represent random-ranking baselines. The predicted fractions also exhibited positive correlations with STHD-derived compositions, with Spearman *ρ* = 0.391 for Plasma, 0.353 for Endothelial, and 0.269 for Pericytes. TRACE also prioritized locations associated with the rare Neuroendocrine population, achieving an AUPRC of 0.680 (95% CI, 0.577–0.762) against a reference prevalence of only 0.004, corresponding to 120 reference-positive bins. These findings indicate that TRACE retains spatial information associated with vascular and immune populations even when they are not consistently assigned as dominant cell types.

#### 2.4.4 TRACE predictions align with measured spatial marker programs

To examine the molecular support for the recovered compartments, we compared measured spatial RNA programs with TRACE-predicted fractions for Tumor III, CAF, and Goblet (Figure 4f). Each 20-gene signature was derived from a discovery subset of the single-cell reference, with gene-level enrichment assessed in held-out reference cells. Representative selected genes included *SLC22A31* and *WNT11* for Tumor III, *SFRP4* and *COL11A1* for CAF, and *SPINK4* and *MUC2* for Goblet. Spatial marker scores summarized measured log-normalized expression relative to expression-matched control genes, providing a transcriptional readout for comparison with the inferred fractions.

The measured Tumor III program broadly coincided with the extensive tumor-rich regions identified by TRACE, while the CAF program highlighted the central-left stromal compartment. These spatial patterns were supported by strong correlations between measured marker scores and predicted fractions for Tumor III (Spearman *ρ* = 0.716; 95% CI, 0.706–0.723) and CAF (*ρ* = 0.688; 95% CI, 0.647–0.727). The Goblet program highlighted the elongated domain toward the lower center-right that TRACE also localized, with a more modest positive association across the tissue (*ρ* = 0.221; 95% CI, 0.149–0.295). These results support the molecular consistency of the major inferred compartments, particularly Tumor III and CAF, through their correspondence with measured spatial transcriptional programs.

Together, the spatial maps, cell-type-specific evaluations, measured marker programs, and cross-run analyses support TRACE’s recovery of major malignant and nonmalignant compartments while demonstrating additional spatial discrimination of less dominant cellular populations in this CRC section. Further analyses of cell-type-resolved reference concordance, ranking performance, marker-gene validation, and robustness of spatial marker associations are provided in Supplementary Section S2.

### 2.5 Mouse olfactory bulb

We next evaluated TRACE on the mouse olfactory bulb (MOB), a bilaterally organized tissue whose H&E section reveals a two-lobed architecture and layered internal structure (Figure 5a). The dataset contained 1,185 spatial spots and 17,447 genes, and we used the 10x Visium 10-domain annotation as an external reference for regional organization. We compared the nine mapped domains recovered by TRACE with this reference and examined their spatial topology, cellular composition, and associated transcriptional programs.

**Figure 5:**
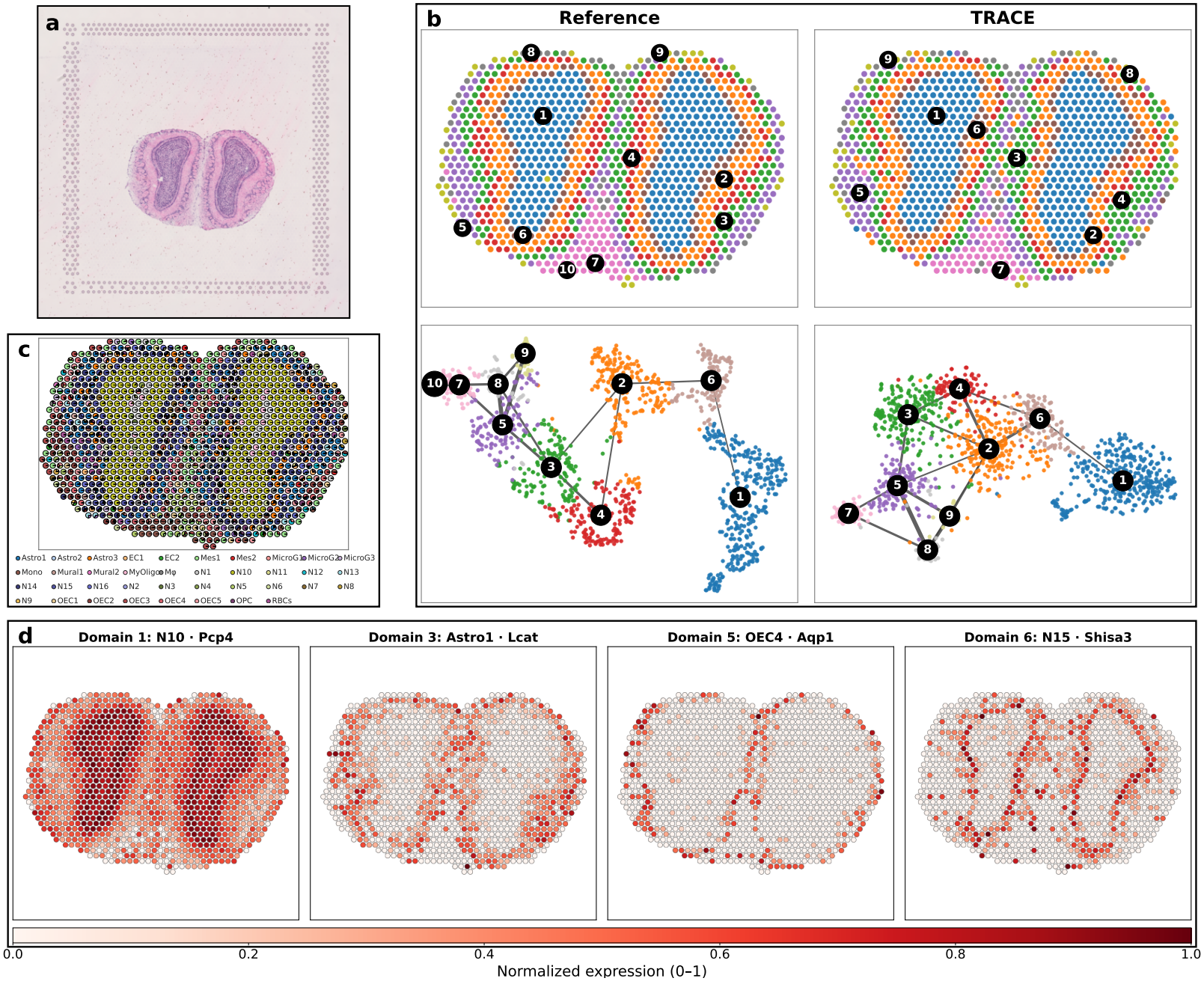
TRACE recovers spatial cellular organization and associated molecular programs in the mouse olfactory bulb. **(a)** H&E image of the MOB section. **(b)** Reference and predicted domain maps with corresponding t-SNE/PAGA graphs; node labels indicate domains and edge thickness indicates connectivity strength. **(c)** Spot-wise predicted cell-type compositions, with pie-chart sectors representing cell-type fractions. **(d)** Expression maps of *Pcp4, Lcat, Aqp1*, and *Shisa3*, illustrating the representative domain–cell-type–gene associations Domain 1–N10–*Pcp4*, Domain 3–Astro1–*Lcat*, Domain 5–OEC4–*Aqp1*, and Domain 6–N15–*Shisa3*, respectively. Expression values are scaled to 0–1 for visualization.

#### 2.5.1 TRACE recovers the major MOB compartments and preserves their coarse topology

At the spatial level, the predicted map reproduces the dominant bilobed partition of the section, including the large central compartment, the surrounding stripe-like bands, and the peripheral non-neuronal territories, while missing only a singleton reference region (domain 10) (Figure 5b, top). Additionally, we constructed PAGA graphs (Wolf et al. 2019) on the reference and predicted two dimensional embeddings, individually, by first building a 15-nearest-neighbor graph among spots and then collapsing spot-level neighborhoods into cluster-level connectivity. The predicted graph recovered 15 of 16 reference positive edges (recall = 0.938, F1 = 0.857), and the agreement remained substantial even when restricted to the displayed backbone edges (F1 = 0.786). Node-level organization was also stable, with a degree Pearson correlation of 0.844, indicating that highly connected and peripheral domains were largely preserved. Thus, even though TRACE merges away a singleton reference domain, it retains the coarse inter-domain topology of the MOB rather than merely matching its 2D layout.

#### 2.5.2 TRACE captures spatially organized cellular compositions in the MOB

We next characterized the cellular landscape of the MOB using spot-wise predicted cell-type proportions (Figure 5c). Across 1,185 spots and 38 cell types, neuronal populations accounted for the largest fraction of the inferred composition (55.9%), followed by olfactory ensheathing cells (14.1%) and astrocytes (12.1%). This cellular diversity is consistent with previous single-cell and spatial transcriptomic studies identifying distinct neuronal and glial populations within the MOB (Tepe et al. 2018; Fang et al. 2023).

The predicted compositions exhibited pronounced spatial compartmentalization, with distinct cellular populations concentrated within anatomically organized regions. The median dominant cell-type fraction was 0.958 (IQR: 0.710–0.998), with 75.9% of spots exceeding a dominance threshold of 0.7. Correspondingly, the median Shannon entropy was 0.219 nats (IQR: 0.014–0.822), reflecting predominantly concentrated spot-level compositions alongside more heterogeneous regions. Such spatial segregation is consistent with the established laminar organization of the MOB, where distinct neuronal and glial populations occupy specialized anatomical compartments (Wang et al. 2022).

To evaluate spatial compositional organization, we calculated the Jensen–Shannon divergence (JSD) between neighboring spots across 3,423 spatial edges. The observed mean JSD was 0.631, significantly lower than the spatially shuffled baseline of 0.875 (1,000 permutations; *P* = 0.001), indicating non-random spatial organization. We further investigated whether the relatively high neighboring-spot divergence was associated with transitions between anatomical compartments. Using predicted domain annotations, the mean JSD was substantially higher across domain boundaries (0.857) than within domains (0.437), representing a 1.96-fold difference. A similar pattern was observed using external reference domains (0.829 versus 0.479; 1.73-fold). Although boundary edges accounted for only 46.1% of neighboring pairs under predicted domains, they contributed 62.7% of the total neighboring-pair divergence. Together, these findings indicate that the inferred cellular compositions exhibit non-random spatial organization, with pronounced compositional differences associated with anatomical compartment boundaries, consistent with the layered cellular architecture of the MOB.

#### 2.5.3 Domain-associated markers support biologically interpretable cellular identities

We further validated the molecular identities of the recovered domains by examining whether domain-enriched genes were also supported by corresponding cell-type-associated marker programs. Using one-versus-rest differential expression analysis, we identified enriched genes for each predicted domain and cell-type-associated spot group and examined their agreement with external reference-domain markers. Across domains, the predicted and reference top-50 marker lists overlapped by an average of 21.1 genes.

Figure 5d illustrates four representative domain–cell-type–gene associations among the recovered regions. Domain 1 was associated with N10 and supported by *Pcp4*, which showed consistent enrichment at both the domain (Δ = 1.62) and cell-type (Δ = 1.66) levels. Similarly, domain 3 was associated with Astro1 through *Lcat* (Δ = 1.19 and 1.32), domain 5 with OEC4 through *Aqp1* (Δ = 1.58 and 1.80), and domain 6 with N15 through *Shisa3* (Δ = 1.93 and 1.78). Here, Δ denotes the difference in mean normalized expression between the corresponding group and its complement. All four markers exhibited significant enrichment in both analyses (FDR-adjusted *P <* 10^*−*24^).

These associations were further supported by additional markers within the same regions, including *Ctxn1* and *Gng4* for domain 1/N10, *Ptn* and *Npy* for domain 5/OEC4, and *Klhl30* for domain 6/N15. Comparable relationships were observed across other domains: domain 4 shared *Olfm1* and *Cdhr1* with N14, domain 8 shared *Fmod* and *Slc13a4* with Mes1, and domain 9 shared *Ptgds* with OEC3. Domain 7 exhibited markers associated with multiple populations, including *H2-Eb1* (Mono), *Plekha4* (N5), and *Fabp7* (OEC2), consistent with a mixed cellular compartment. Domain 2 was characterized primarily by mitochondrial transcripts, including *mt-Co1, mt-Co2*, and *mt-Co3*, which also appeared among Astro3-associated markers. Overall, these relationships demonstrate that the recovered spatial domains are accompanied by coherent transcriptional programs consistent with their inferred cellular compositions, providing molecular support beyond spatial partitioning alone.

#### 2.5.4 Gene–cell-type associations recover coherent marker programs

We further examined whether the inferred cellular populations were supported by coherent gene-expression programs using a gene–cell-type association network (Figure 6). Across the 1,185 MOB spots, the network contained 34 cell types, 167 significant associations, and 161 unique marker genes, with six genes shared between multiple cell types. Distinct lineage-specific programs were apparent across neuronal, astrocytic, olfactory ensheathing cell (OEC), oligodendroglial, vascular, mesenchymal, and hematopoietic populations (Tepe et al. 2018). Among the strongest associations, *Pcp4* marked N10 (normalized-expression contrast = 1.66), *Lcat* marked Astro1 (1.32) (Hirsch-Reinshagen et al. 2009), and *Aqp1* marked OEC4 (1.80) (Shields et al. 2010), while N14 and N15 shared the neuronal markers *Slc17a7* and *Cdhr1* (Zeppilli et al. 2021). *Additional lineage-consistent programs included Gjc2* in MyOligo (Wasseff and Scherer 2011) and the MHC-II genes *H2-Aa, H2-Eb1*, and *H2-Ab1* in Mono (Barman et al. 2022). Several markers, including *Aqp1, Fabp7, Ptn, Cdhr1*, and *Slc17a7*, were shared across closely related populations, indicating both subtype-specific and common lineage programs. Importantly, the network provides complementary molecular support for the representative Domain 1–N10–*Pcp4*, Domain 3–Astro1–*Lcat*, Domain 5–OEC4–*Aqp1*, and Domain 6–N15–*Shisa3* relationships identified in the spatial analysis. Additional details on domain–cell-type enrichment, differential gene expression, reference-marker concordance, and gene–cell-type associations, together with representative statistics and complete association tables, are provided in Supplementary Section S3.

**Figure 6:**
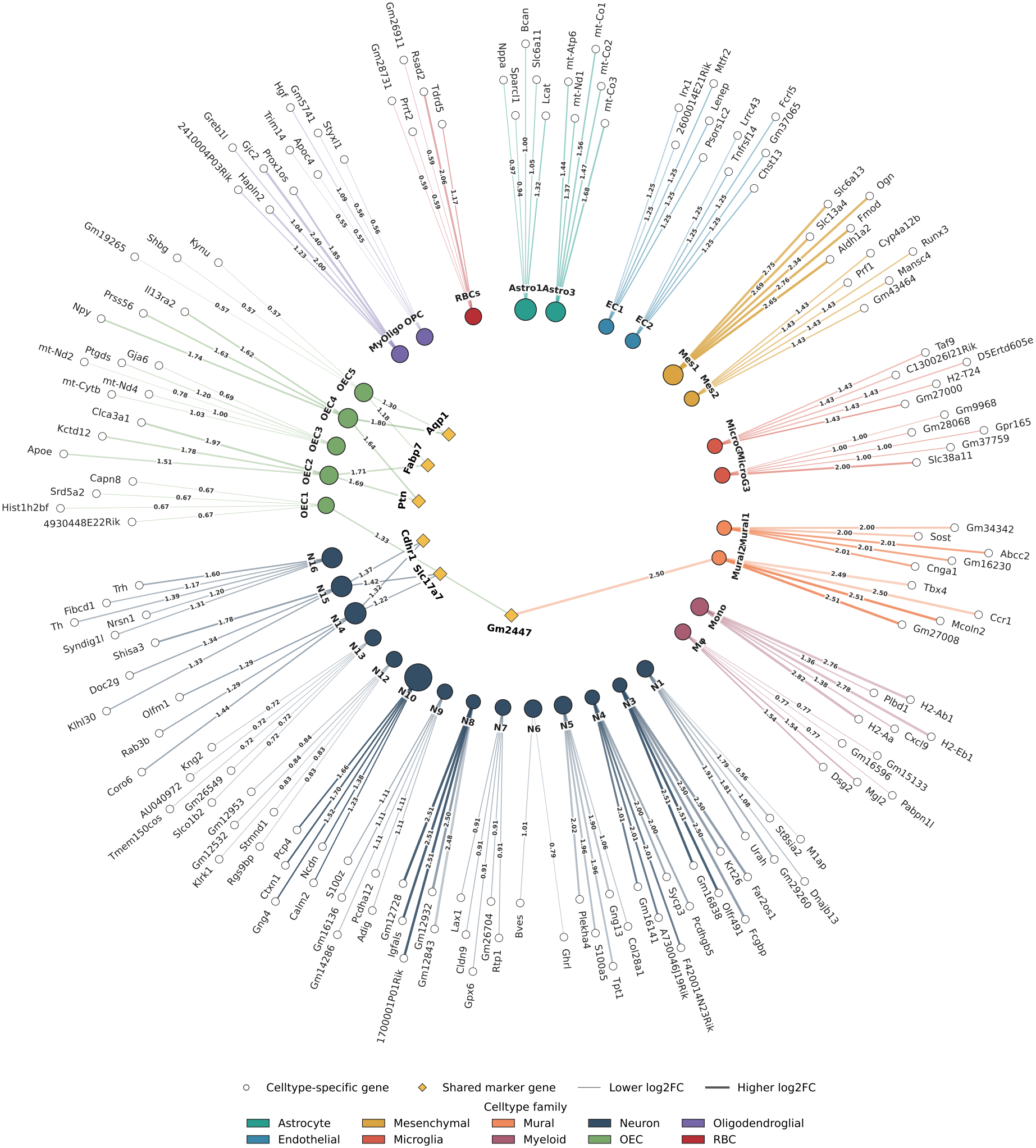
Gene–cell-type association network in the mouse olfactory bulb. Cell-type node size reflects the number of assigned spots, edge width and labels indicate normalized-expression contrast, and edge opacity represents adjusted significance. Circular nodes denote nonshared selected markers, whereas diamonds indicate shared markers. Node colors represent broad cell-type families.

## 3 Discussion

TRACE integrates reference-guided cellular composition estimation with spatial tissue organization by jointly modeling real spatial spots and reference-derived pseudo-spots. Through supervised mixture information, spatial and transcriptional relationships, and reference-guided expression reconstruction, the framework encourages biologically consistent composition estimates. Across three Spatial Mouse Atlas benchmarks, TRACE ranked first in 32 of 33 dataset–metric comparisons, demonstrating advantages in proportion accuracy, distributional fidelity, mixture structure, and cell-type support recovery. Its consistent performance across these complementary metrics highlights the ability to recover both cellular abundances and the structural characteristics of their mixtures.

In CRC, TRACE recovered major malignant, stromal, and nonmalignant epithelial compartments, with five well-recovered populations representing 77.3% of reference-dominant bins. Beyond dominant labels, continuous composition estimates captured additional spatial signals associated with Plasma, Endothelial, Pericytes, and Neuroendocrine populations. Measured marker programs provided complementary molecular support, particularly for Tumor III and CAF. Cross-run consistency provided an additional perspective on prediction reliability. In CRC, consensus dominant labels matched the reference in 87.3% of bins where all available runs agreed, compared with 36.4% where runs disagreed. Lower consistency also coincided with greater compositional divergence, suggesting that prediction stability can help identify regions requiring closer examination. Incorporating such information alongside composition maps may improve interpretability, although reproducibility alone does not establish correctness.

The MOB analysis demonstrates that spatial coherence need not imply uniformly smooth predictions. TRACE recovered major tissue compartments and their coarse inter-domain relationships, with greater compositional differences across domain boundaries than within domains, including those defined by the original 10x Visium annotations. The preservation of most reference PAGA connections further supported regional topology, while domain-associated markers and gene–cell-type associations connected inferred compartments with measured transcriptional programs. This correspondence illustrates the utility of cellular composition estimates for interpreting regional tissue organization and molecular identity.

TRACE also offers opportunities for broader biological applications, including investigations of tissue microenvironments and changes in cellular organization across developmental stages and disease conditions. Applying the framework to additional tissues and spatial transcriptomics platforms, together with alternative single-cell references, could extend its applicability across diverse biological settings. Three-dimensional extensions could characterize cellular distributions across aligned tissue sections or reconstructed volumes, while integration with spatial proteomic, epigenomic, and histological measurements could connect inferred compositions with complementary molecular and anatomical information. Additional confidence measures and independent biological validation could further strengthen the interpretation of spatial predictions, supporting more comprehensive characterization of complex tissue architectures.

Overall, TRACE provides a framework for cellular composition estimation and biologically interpretable tissue characterization. Its quantitative performance and biological applications demonstrate the value of integrating reference-guided inference with spatial information to recover cellular mixtures, regional organization, and associated transcriptional programs.

## 4 Methodology

### 4.1 Overview

TRACE estimates cellular compositions by jointly modeling real spatial transcriptomics spots and reference-derived pseudo-spots with known compositions. The pseudo-spots provide supervised anchors for unlabeled tissue observations. A shared graph combines spatial neighborhoods with transcriptional relationships within and between the two spot groups, allowing reference-derived information to guide spatial inference. A graph variational encoder learns latent representations, which a composition decoder converts into nonnegative cell-type proportions summing to one. A reference expression basis connects these estimates to gene-expression reconstruction. Training combines molecular consistency, pseudo-spot supervision, and composition regularization to support cellular and regional characterization. Table 1 summarizes the principal notation; auxiliary quantities are defined where introduced.

**Table 1:**
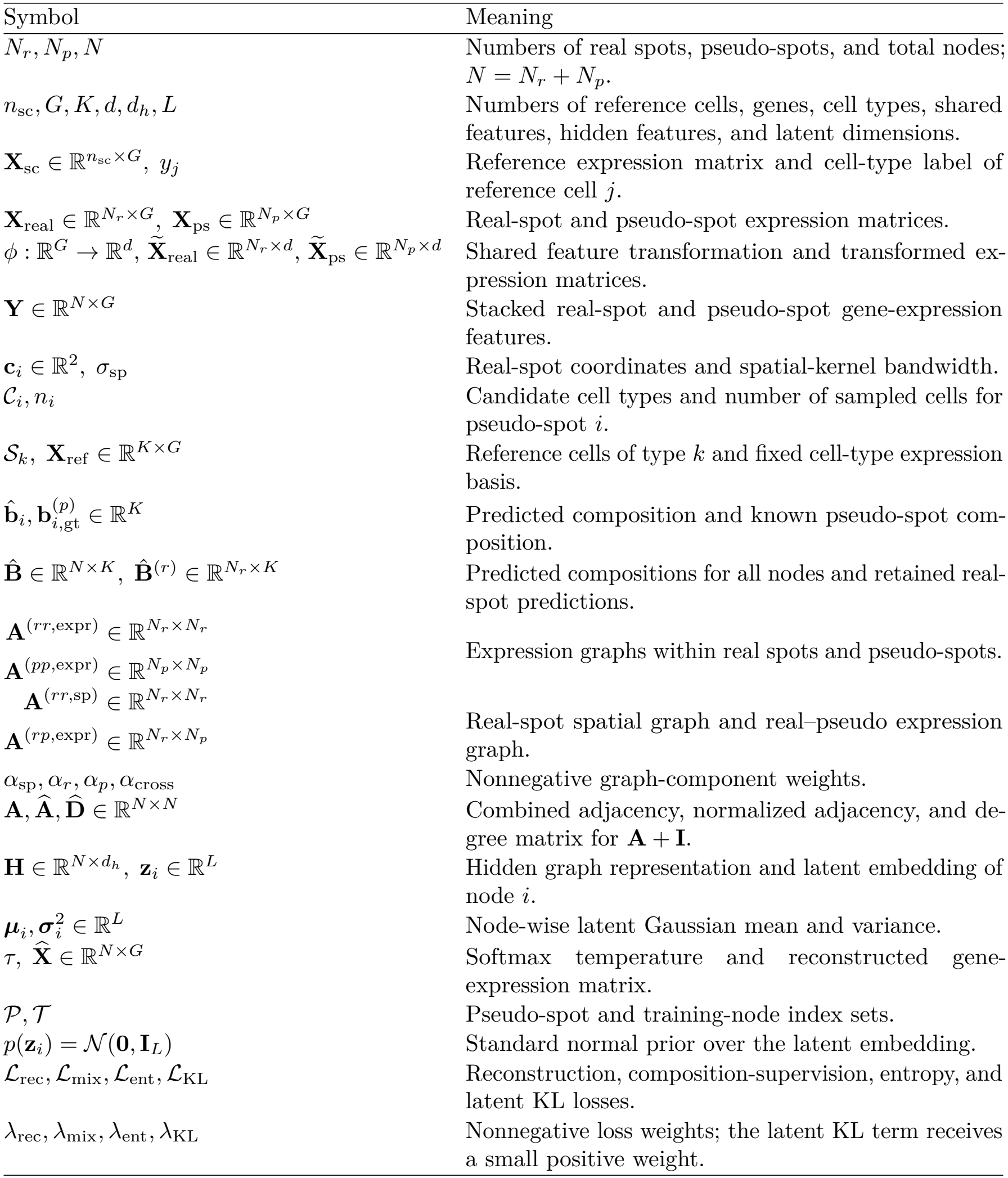
Principal notation used in the methodology.

| Symbol | Meaning |
|---|---|
| *N*<sub>*r*</sub>, *N*<sub>*p*</sub>, *N* | Numbers of real spots, pseudo-spots, and total nodes; *N* = *N*<sub>*r*</sub> + *N*<sub>*p*</sub>. |
| *n*<sub>sc</sub>, *G*, *K*, *d*, *d*<sub>*h*</sub>, *L* | Numbers of reference cells, genes, cell types, shared features, hidden features, and latent dimensions. |
| **X**<sub>sc</sub> ∈ ℝ<sup>*n*<sub>sc</sub>×*G*</sup>, *y*<sub>*j*</sub> | Reference expression matrix and cell-type label of reference cell *j*. |
| **X**<sub>real</sub> ∈ ℝ<sup>*N*<sub>*r*</sub>×*G*</sup>, **X**<sub>ps</sub> ∈ ℝ<sup>*N*<sub>*p*</sub>×*G*</sup> | Real-spot and pseudo-spot expression matrices. |
| *ϕ* : ℝ<sup>*G*</sup> → ℝ<sup>*d*</sup>, **X̃**<sub>real</sub> ∈ ℝ<sup>*N*<sub>*r*</sub>×*d*</sup>, **X̃**<sub>ps</sub> ∈ ℝ<sup>*N*<sub>*p*</sub>×*d*</sup> | Shared feature transformation and transformed ex-pression matrices. |
| **Y** ∈ ℝ<sup>*N*×*G*</sup> | Stacked real-spot and pseudo-spot gene-expression features. |
| **c**<sub>*i*</sub> ∈ ℝ<sup>2</sup>, *σ*<sub>sp</sub> | Real-spot coordinates and spatial-kernel bandwidth. |
| 𝒞<sub>*i*</sub>, *n*<sub>*i*</sub> | Candidate cell types and number of sampled cells for pseudo-spot *i*. |
| 𝒮<sub>*k*</sub>, **X**<sub>ref</sub> ∈ ℝ<sup>*K*×*G*</sup> | Reference cells of type *k* and fixed cell-type expression basis. |
| **b̂**<sub>*i*</sub>, **b**<sub>*i*,gt</sub><sup>(*p*)</sup> ∈ ℝ<sup>*K*</sup> | Predicted composition and known pseudo-spot com-position. |
| **B̂** ∈ ℝ<sup>*N*×*K*</sup>, **B̂**<sup>(*r*)</sup> ∈ ℝ<sup>*N*<sub>*r*</sub>×*K*</sup> | Predicted compositions for all nodes and retained real-spot predictions. |
| **A**<sup>(*rr*,expr)</sup> ∈ ℝ<sup>*N*<sub>*r*</sub>×*N*<sub>*r*</sub></sup><br>**A**<sup>(*pp*,expr)</sup> ∈ ℝ<sup>*N*<sub>*p*</sub>×*N*<sub>*p*</sub></sup> | Expression graphs within real spots and pseudo-spots. |
| **A**<sup>(*rr*,sp)</sup> ∈ ℝ<sup>*N*<sub>*r*</sub>×*N*<sub>*r*</sub></sup><br>**A**<sup>(*rp*,expr)</sup> ∈ ℝ<sup>*N*<sub>*r*</sub>×*N*<sub>*p*</sub></sup> | Real-spot spatial graph and real–pseudo expression graph. |
| *α*<sub>sp</sub>, *α*<sub>*r*</sub>, *α*<sub>*p*</sub>, *α*<sub>cross</sub> | Nonnegative graph-component weights. |
| **A**, **Â**, **D̂** ∈ ℝ<sup>*N*×*N*</sup> | Combined adjacency, normalized adjacency, and de-gree matrix for **A** + **I**. |
| **H** ∈ ℝ<sup>*N*×*d*<sub>*h*</sub></sup>, **z**<sub>*i*</sub> ∈ ℝ<sup>*L*</sup> | Hidden graph representation and latent embedding of node *i*. |
| ***μ***<sub>*i*</sub>, ***σ***<sub>*i*</sub><sup>2</sup> ∈ ℝ<sup>*L*</sup> | Node-wise latent Gaussian mean and variance. |
| *τ*, **X̂** ∈ ℝ<sup>*N*×*G*</sup> | Softmax temperature and reconstructed gene-expression matrix. |
| 𝒫, 𝒯 | Pseudo-spot and training-node index sets. |
| *p*(**z**<sub>*i*</sub>) = 𝒩(**0**, **I**<sub>*L*</sub>) | Standard normal prior over the latent embedding. |
| ℒ<sub>rec</sub>, ℒ<sub>mix</sub>, ℒ<sub>ent</sub>, ℒ<sub>KL</sub> | Reconstruction, composition-supervision, entropy, and latent KL losses. |
| *λ*<sub>rec</sub>, *λ*<sub>mix</sub>, *λ*<sub>ent</sub>, *λ*<sub>KL</sub> | Nonnegative loss weights; the latent KL term receives a small positive weight. |

### 4.2 Pseudo-Spot Construction and Reference Basis

Real spatial spots generally lack known cell-type compositions. We therefore generate synthetic mixtures from annotated reference cells, obtaining expression profiles with exact composition labels. These mixtures provide supervision without requiring labeled spatial observations, while the same reference supplies the cell-type signatures used for expression reconstruction.

Let 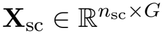 denote the reference expression matrix, with labels *y*_*j*_ *∈ {*1, …, *K}*. Reference and spatial measurements are restricted to shared genes, prioritizing informative markers. For pseudo-spot *i*, we select a candidate set *C*_*i*_ *⊆ {*1, …, *K}* and sample *n*_*i*_ reference cells with labels in this set. Restricting each mixture to a subset of populations represents the limited cellular repertoire contributing to an individual spatial location. Their expression profiles and labels give

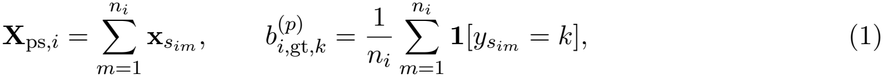

where *s*_*im*_ identifies the *m*th sampled cell and 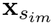 is its expression vector. Varying the sampled cell types and cell counts produces mixtures ranging from concentrated to heterogeneous compositions. Stratified sampling across cell types maintains representation of less abundant populations rather than allowing the synthetic training set to reflect only the most frequent reference classes. Each label vector records the fractions of sampled cells belonging to the respective populations and therefore lies on the probability simplex. These labels establish the supervised correspondence between aggregated expression profiles and cellular mixtures.

For graph construction, a shared transformation *ϕ* : ℝ^*G*^ *→* ℝ^*d*^ maps both sets of observations to comparable features:

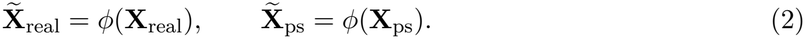

The transformed matrices have dimensions *N*_*r*_ *× d* and *N*_*p*_ *× d*, respectively. Their shared feature space supports expression-based comparisons within and between the two spot groups. Separately, stacking the real and pseudo gene-expression matrices gives the encoder input **Y** *∈* ℝ^*N ×G*^, where *N* = *N*_*r*_ + *N*_*p*_.

A reference basis summarizes the average expression of each cell type:

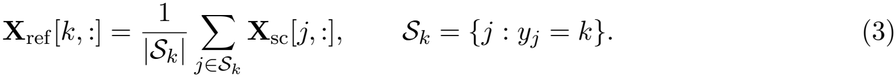

Here, **X**_ref_ *∈* ℝ^*K×G*^ provides the expression dictionary used to reconstruct each spot from its predicted composition. The reference thus supplies both supervised mixtures and a molecular basis for interpreting their estimated proportions.

### 4.3 Joint Graph Construction

The joint graph combines local tissue neighborhoods, expression similarity within each spot group, and molecular correspondence between real and pseudo-spots. These relationships allow message passing to incorporate tissue context while connecting unlabeled observations with supervised mixtures. Pseudo-spots do not have tissue coordinates and therefore participate through expression-based edges rather than the spatial-neighborhood component.

Let 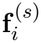 denote an *ℓ*_2_-normalized row of the transformed feature matrix for group *s ∈ {r, p}*. The real–real and pseudo–pseudo expression graphs are defined together as

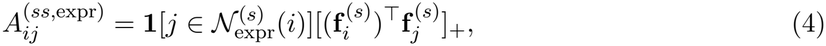

where 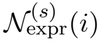 is the expression-neighbor set within group *s* and [*x*]_+_ = max(*x*, 0). Restricting similarities to these neighborhoods connects molecularly related observations without linking every pair of nodes.

For real spots with coordinates **c**_*i*_ *∈* ℝ^2^, spatial proximity is encoded using an RBF-weighted graph:

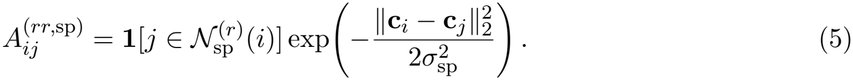

Here 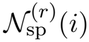is the spatial-neighbor set and *σ*_sp_ *>* 0 controls distance weighting. This component retains local tissue connectivity independently of expression-based neighborhoods.

Real–pseudo links are restricted to mutual nearest neighbors. Let *ℳ* contain pairs (*i, j*) satisfying both *j ∈ N*_*r→p*_(*i*) and *i ∈ N*_*p→r*_(*j*). Their weights are

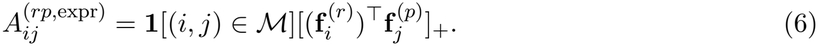

This filtering retains reciprocal expression matches through which pseudo-spot supervision can inform real-spot representations. The expression graph within pseudo-spots additionally organizes synthetic observations by molecular resemblance, complementing their composition labels.

For nonnegative component weights, define the real–real block as **A**_*rr*_ = *α*_sp_**A**^(*rr*,sp)^ + *α*_*r*_**A**^(*rr*,expr)^. The real–real, real–pseudo, and pseudo–pseudo blocks have dimensions *N*_*r*_ *× N*_*r*_, *N*_*r*_ *× N*_*p*_, and *N*_*p*_ *× N*_*p*_, respectively. The combined adjacency is

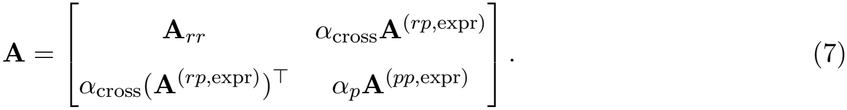

Self-loops and degree normalization yield

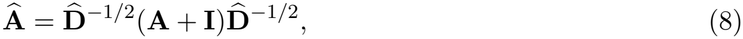

where 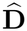 is the degree matrix of **A** + **I**. The component weights control the contributions of spatial, within-group, and real–pseudo relationships, while normalization accounts for differences in node degree during message passing.

### 4.4 Graph Variational Encoder

The encoder maps node features to stochastic latent representations conditioned on the joint graph. Neighborhood aggregation allows each representation to reflect both the spot’s expression profile and information from connected real or pseudo-spots. A hidden graph representation is computed as

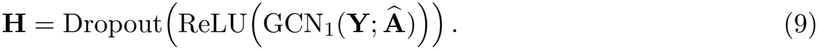

Separate graph-convolution heads estimate the latent mean and log-variance:

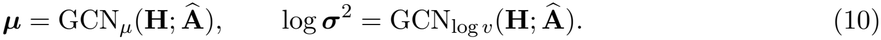

The log-variance is clamped elementwise for numerical stability. For encoder parameters *θ*, the node-wise Gaussian distribution and reparameterized sample are

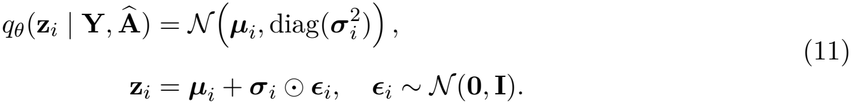

The mean and variance arrays have dimensions *N × L*. Each node distribution uses a diagonal covariance, with its parameters conditioned on graph-aggregated features. Each **z**_*i*_ *∈* ℝ^*L*^ is passed to the composition decoder. Reparameterization permits gradients from the downstream losses to update the encoder through the sampled representation.

### 4.5 Composition Decoder and Reference-Guided Expression Model

The decoder converts each latent embedding into a mixture over the *K* reference cell types. A hidden transformation and output layer produce the logits:

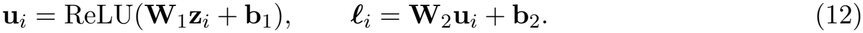

The weights **W**_1_, **W**_2_ and biases **b**_1_, **b**_2_ are learned jointly with the encoder. With temperature *τ >* 0, which controls the concentration of the softmax output, the predicted proportions and reconstructed expression are

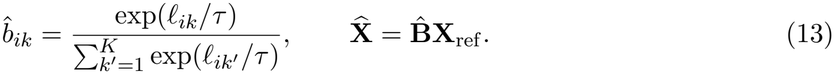

The softmax places 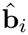 on the probability simplex, with 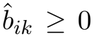 and 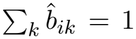. Stacking the predicted vectors gives 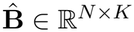 and therefore 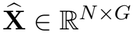. Each reconstructed profile is a convex combination of fixed reference signatures. Coupling the decoder to this basis links composition estimates to gene-expression space, allowing the reconstruction objective to constrain mixtures that satisfy the simplex requirement but inadequately explain the molecular observations.

### 4.6 Training Objective

Training combines expression reconstruction, pseudo-spot composition supervision, entropy regularization, and latent Kullback–Leibler (KL) regularization:

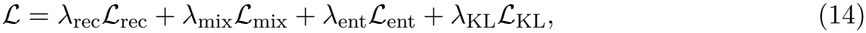

where the nonnegative weights control the contribution of each term, with a small positive weight assigned to *λ*_KL_. Let *T* and *P* denote the training-node and pseudo-spot index sets, respectively.

The reconstruction loss encourages molecular consistency by requiring predicted cellular mixtures to explain the observed expression through reference signatures:

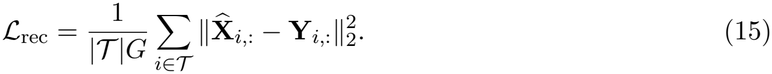

Because 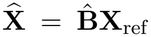, this term constrains composition estimates through the fixed reference expression basis, including for real spots without composition labels.

Known pseudo-spot compositions provide direct supervision, anchoring the predicted proportions to reference-derived mixtures and facilitating information transfer to unlabeled real spots:

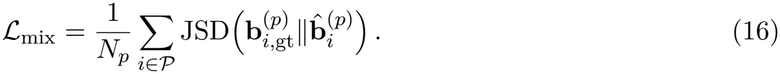

For **m** = (**p** + **q**)*/*2,

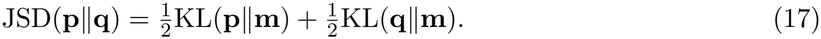

This loss anchors predictions to known mixtures, with supervisory information shared through graph-based learning.

Entropy regularization discourages unnecessarily diffuse assignments by favoring concentrated compositions over predictions that distribute small proportions across many cell types:

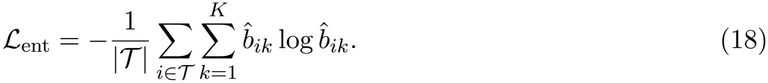

Finally, latent KL regularization constrains the learned latent distributions toward a standard normal prior, limiting excessive deviation and promoting stable variational representations. Specifically, it penalizes deviations of the approximate posterior *q*_*i*_ = *q*_*θ*_(**z**_*i*_ | **Y, Â**) from the prior *p*(**z**_*i*_) = *N* (**0, I**). For the diagonal Gaussian posterior, its closed form is

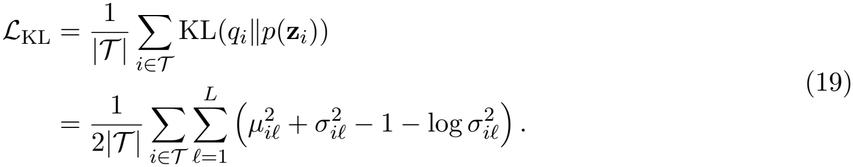

Here, *ℓ* indexes latent dimensions and logarithms are natural. Unlike the composition-level JSD loss, this term regularizes the latent distributions. Together, the four objectives encourage molecular consistency, agreement with known mixtures, selective composition estimates, and regularized latent representations.

### 4.7 Training Protocol and Prediction

All pseudo-spots are included in training, while real spots are partitioned into training and validation subsets. The training-node set therefore contains supervised pseudo-spots and unlabeled real training spots. After optimization, the model produces **B** for all nodes; its real-node block, 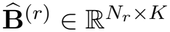, is retained for inference. These proportions support spot-level composition analysis and downstream characterization of cellular distributions, regional organization, and associated transcriptional programs.

## 4.8 Software availability

Source code is available at https://github.com/compbiolabucf/TRACE.

## Supporting information

Supplementary File S1: CRC marker gene validation

## 5 Competing interests

No competing interest is declared.

## 6 Acknowledgments

This work was supported by grants from the National Science Foundation (NSF) [NSF-III2246796 and NSF-SHF2551105]

## Author contributions

M.N.A. designed and implemented the TRACE model. M.N.A., A.A.M., and J.Z. designed and conducted the experiments. M.N.A., Q.L., and W.Z. drafted the manuscript. W.Z. and Q.L. supervised the work and provided guidance on improving both the model and the manuscript.

## Notes

### Competing Interest Statement

The authors have declared no competing interest.

