## Supplementary Materials for "TRACE integrates spatial and single-cell transcriptomics to resolve cellular composition and tissue organization"

#### S1 Evaluation Metrics

Let $\mathbf{P}, \mathbf{Q} \in [0,1]^{N \times K}$ denote the reference and predicted cell-type proportions, respectively, for $N$ spots and $K$ cell types. Each row is a probability distribution satisfying $\sum_{k=1}^{K} P_{ik} = \sum_{k=1}^{K} Q_{ik} = 1$.

**Mean absolute error (MAE).** MAE measures the average absolute deviation between predicted and true cell-type proportions:

$$\mathrm{MAE} = \frac{1}{NK} \sum_{i=1}^{N} \sum_{k=1}^{K} |P_{ik} - Q_{ik}|. \tag{1}$$

**Concordance correlation coefficient (CCC).** CCC measures agreement in correlation and calibration. Let $\mathbf{x} = \mathrm{vec}(\mathbf{P})$ and $\mathbf{y} = \mathrm{vec}(\mathbf{Q})$. Then

$$\mathrm{CCC} = \frac{2\,\mathrm{Cov}(\mathbf{x}, \mathbf{y})}{\mathrm{Var}(\mathbf{x}) + \mathrm{Var}(\mathbf{y}) + (\bar{x} - \bar{y})^2 + 10^{-8}}, \tag{2}$$

where population variances and covariance are used.

**Jensen–Shannon divergence (JSD).** For probability vectors $\mathbf{p}$ and $\mathbf{q}$, define $\mathbf{m} = (\mathbf{p} + \mathbf{q})/2$. Then

$$\mathrm{JSD}(\mathbf{p}, \mathbf{q}) = \frac{1}{2} D_{\mathrm{KL}}(\mathbf{p} \| \mathbf{m}) + \frac{1}{2} D_{\mathrm{KL}}(\mathbf{q} \| \mathbf{m}), \tag{3}$$

where $D_{\mathrm{KL}}$ uses natural logarithms. Before evaluation, $10^{-12}$ is added to each proportion, followed by renormalization to unit sum. Spot-level and global JSD are

$$\begin{aligned} \mathrm{JSD}_{\mathrm{spot}} &= \frac{1}{N} \sum_{i=1}^{N} \mathrm{JSD}(\mathbf{P}_i, \mathbf{Q}_i), \\ \mathrm{JSD}_{\mathrm{global}} &= \mathrm{JSD}(\bar{\mathbf{P}}, \bar{\mathbf{Q}}), \end{aligned} \tag{4}$$

where $\bar{\mathbf{P}} = N^{-1} \sum_i \mathbf{P}_i$ and $\bar{\mathbf{Q}} = N^{-1} \sum_i \mathbf{Q}_i$. The global metric compares mean cell-type abundances without considering their spatial locations. The benchmark JSD metrics use natural logarithms and are reported in nats; JSD values in the CRC and MOB analyses use base-2 logarithms and are reported in bits.

**Hellinger distance.** Hellinger distance measures the discrepancy between two probability distributions:

$$H(\mathbf{p}, \mathbf{q}) = \frac{1}{\sqrt{2}} \sqrt{\sum_{k=1}^{K} (\sqrt{p_k} - \sqrt{q_k})^2}. \tag{5}$$

The spot-level and global metrics are

$$\begin{aligned} H_{\text{spot}} &= \frac{1}{N} \sum_{i=1}^{N} H(\mathbf{P}_i, \mathbf{Q}_i), \\ H_{\text{global}} &= H(\bar{\mathbf{P}}, \bar{\mathbf{Q}}). \end{aligned} \tag{6}$$

**Absolute entropy error (EntropyAbs).** EntropyAbs quantifies differences in compositional heterogeneity:

$$\text{EntropyAbs} = \frac{1}{N} \sum_{i=1}^{N} \left| \mathcal{H}(\mathbf{P}_i) - \mathcal{H}(\mathbf{Q}_i) \right|, \tag{7}$$

where $\mathcal{H}(\mathbf{p}) = -\sum_k p_k \ln p_k$, with $0 \ln 0 = 0$.

**Dominance-profile L1 error.** For each spot, let $P_{i,(k)}$ and $Q_{i,(k)}$ denote the proportions sorted independently in descending order. Define cumulative profiles

$$C_{ik}^{P} = \sum_{\ell=1}^{k} P_{i,(\ell)}, \qquad C_{ik}^{Q} = \sum_{\ell=1}^{k} Q_{i,(\ell)}. \tag{8}$$

The dominance-profile error is

$$\text{DominanceProfileL1} = \frac{1}{NK} \sum_{i=1}^{N} \sum_{k=1}^{K} |C_{ik}^{P} - C_{ik}^{Q}|. \tag{9}$$

This measures agreement in the cumulative prominence of dominant mixture components, independently of their cell-type identities.

**Cell-type support recovery.** For each spot $i$, define the true and predicted support sets using the fixed threshold $\delta = 0.05$:

$$T_i = \{k : P_{ik} > 0.05\}, \qquad S_i = \{k : Q_{ik} > 0.05\}. \tag{10}$$

Spot-level precision and recall are

$$\text{Prec}_i = \frac{|T_i \cap S_i|}{|S_i|}, \qquad \text{Rec}_i = \frac{|T_i \cap S_i|}{|T_i|}. \tag{11}$$

The three support-recovery metrics are

$$
\begin{aligned}
\text{SupportF1} &= \frac{1}{N}\sum_{i=1}^{N}\frac{2\,\text{Prec}_i\,\text{Rec}_i}{\text{Prec}_i+\text{Rec}_i},\\
\text{SupportJaccard} &= \frac{1}{N}\sum_{i=1}^{N}\frac{|T_i\cap S_i|}{|T_i\cup S_i|},\\
\text{SupportPrecision} &= \frac{1}{N}\sum_{i=1}^{N}\frac{|T_i\cap S_i|}{|S_i|}.
\end{aligned}
\tag{12}
$$

All support metrics are computed per spot and then averaged across spots. Undefined ratios arising from empty support sets or zero denominators are assigned a value of zero.

### S2 Supplementary validation of cellular organization in human colorectal cancer

**Marker discovery and held-out enrichment.** The single-cell reference contained 226,856 cells across 38 annotated populations. A seeded, cell-type-stratified split allocated 70% of cells to marker discovery and 30% to validation. Discovery used counts normalized to 10,000 per cell (CP10K). Candidate genes required at least 10% detection in the target population, a $\log_2$ fold change of at least 1 relative to the equally weighted mean of other cell types, and a nonnegative $\log_2$ fold change relative to the strongest competing type, using a 0.1-CP10K pseudocount. Mitochondrial and ribosomal genes and *MALAT1* were excluded. Ranking by separation from the strongest competitor yielded 20-gene programs for Tumor III, CAF, and Goblet.

Each selected gene was evaluated in held-out cells against both its strongest competing annotation, fixed during discovery, and all other annotations pooled. One-sided, asymptotic, tie-corrected Mann–Whitney $U$ tests compared $\log(1+\text{CP10K})$ expression. Benjamini–Hochberg correction was applied across the full set of 1,442 gene–contrast tests, rather than recalculated for the three displayed programs. At $q < 0.05$, 17/20 Tumor III, 11/20 CAF, and 19/20 Goblet genes were enriched relative to their strongest competitors; all 20 genes in each program were enriched relative to pooled other populations (Supplementary Table S1). These results support the selected programs while showing that separation from competing subtypes is more demanding than separation from the pooled remainder.

The complete 60-gene table, including discovery rank, comparator identity, validation sample sizes, detection fractions, $\log_2$ fold changes, Mann–Whitney AUCs, and adjusted $q$-values, is provided in `Supplementary_File_S1.csv`. All selected genes are retained, including those not significant against their strongest competitor.

**Spatial marker scoring and sensitivity analyses.** Spatial marker scores were calculated as the mean $\log(1+\text{CP10K})$ expression of selected genes minus the mean expression of matched control genes. Controls were sampled from 25 mean-expression bins, with up to 50 controls per occupied marker bin and a fixed signature-specific seed. Correlations used the

Table S1: **Held-out enrichment of the main-figure marker programs.** Counts indicate genes with $q < 0.05$ among the 20 selected genes per program, using the full 1,442-test correction family. The complete per-gene results form the electronic component of this table.

| Program | Validation target cells | Significant versus strongest competitor | Significant versus pooled others |
| --- | --- | --- | --- |
| Tumor III | 3,656 | 17/20 | 20/20 |
| CAF | 3,563 | 11/20 | 20/20 |
| Goblet | 4,041 | 19/20 | 20/20 |

original scores, not the percentile-clipped, 0–1-scaled values used for visualization. These scores measure relative transcriptional enrichment rather than cell fractions.

Two sensitivity analyses assessed whether molecular concordance persisted after changing the marker inputs or accounting for measured sequencing depth (Supplementary Table S2). Alternative 20-gene signatures excluded the union of genes appearing in the six runs’ saved model-marker lists. Positive associations persisted for Tumor III ($\rho = 0.523$), CAF ($\rho = 0.509$), and Goblet ($\rho = 0.151$). Separately, rank-residual adjustment for UMI count and detected-gene count yielded associations of 0.519, 0.580, and 0.230, respectively. The strongest molecular support therefore remained with Tumor III and CAF under both checks.

Primary and alternative-signature intervals were obtained from 1,000 paired spatial-block bootstrap replicates, resampling 365 occupied $20 \times 20$ array-bin blocks, approximately $320 \times 320\,\mu\mathrm{m}$, with replacement. Weighted observations were re-ranked within each replicate, including ties. These are pointwise 95% percentile intervals without multiplicity adjustment across programs. No bootstrap intervals were calculated for the depth-adjusted estimates. Because the alternative signatures use different genes, changes in correlation magnitude are not a controlled estimate of the effect of gene reuse.

Table S2: **Sensitivity of TRACE–marker concordance to marker selection and sequencing depth.** Primary and alternative signatures each contain 20 genes and are evaluated on the same 32,560 bins. Brackets indicate 95% spatial-block bootstrap intervals. Alternative signatures exclude genes in the saved model-marker lists. Depth-adjusted values use the primary signatures and are reported without confidence intervals.

| Program | Primary signature Spearman $\rho$ | Alternative signature Spearman $\rho$ | Depth-adjusted association |
| --- | --- | --- | --- |
| Tumor III | 0.716<br>[0.706, 0.723] | 0.523<br>[0.510, 0.535] | 0.519 |
| CAF | 0.688<br>[0.647, 0.727] | 0.509<br>[0.466, 0.555] | 0.580 |
| Goblet | 0.221<br>[0.149, 0.295] | 0.151<br>[0.097, 0.205] | 0.230 |

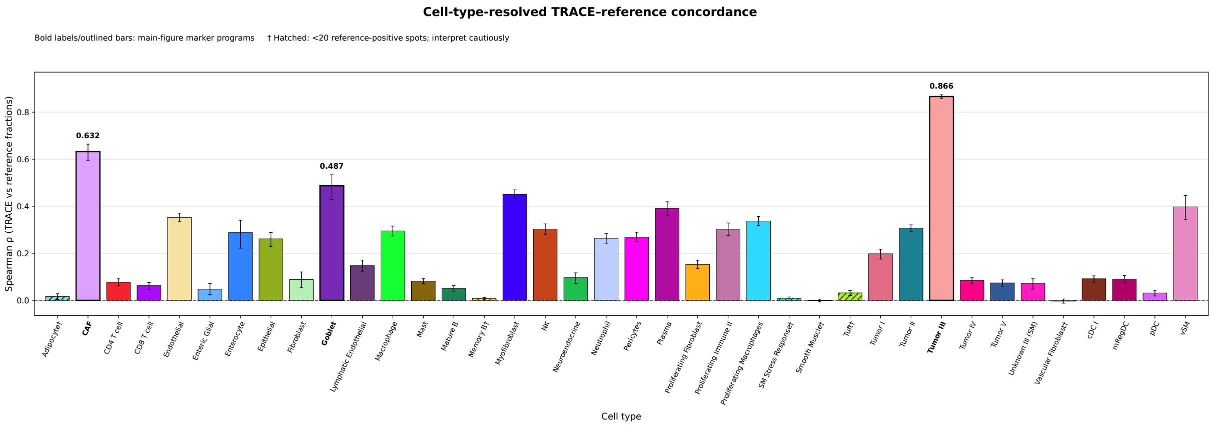


Figure S1: **Cell-type-resolved TRACE–reference concordance.** Spearman correlations between TRACE consensus fractions and aggregated STHD reference fractions across 32,560 matched $16\,\mu$m bins for all 38 populations. Whiskers indicate approximate pointwise 95% fixed-rank spatial-block bootstrap intervals from 2,000 resamples, excluding undefined replicates. Bold labels and outlined bars highlight the three main-figure marker programs. Hatching and daggers identify populations with fewer than 20 reference-positive spots. These correlations assess fraction-to-reference concordance, not marker enrichment or absolute abundance accuracy.

**Cell-type-resolved agreement with the spatial reference.** To assess recovery beyond the three main-figure programs, we compared TRACE consensus fractions with aggregated STHD reference fractions for all 38 populations (Supplementary Figure S1). These correlations compare two composition estimates and are distinct from correlations with measured RNA marker scores. Concordance was highest for Tumor III ($\rho = 0.866$), CAF ($\rho = 0.632$), and Goblet ($\rho = 0.487$), with additional correspondence for Myofibroblast ($\rho = 0.451$) and vSM ($\rho = 0.397$). Nineteen populations had correlations below 0.10, indicating that recovery of major compartments did not extend uniformly to finer subtypes.

The displayed intervals use 2,000 spatial-block bootstrap replicates with ranks fixed from the full matched set, rather than re-ranked within each replicate, and are therefore approximate pointwise intervals. Undefined replicates were omitted. Six populations with fewer than 20 reference-positive spots are flagged in the figure; Memory B and SM Stress Response each had only two such spots.

### S3 Molecular Validation in the Mouse Olfactory Bulb

**Analysis overview.** We evaluated cellular and molecular associations across 1,185 spatial spots, nine predicted domains, and 38 cell types. Domain–cell-type enrichment was assessed by comparing predicted proportions within each domain against the remaining spots using one-sided Mann–Whitney U tests, followed by Benjamini–Hochberg correction across 342 comparisons. Positive mean differences with $q < 0.05$ identified 72 enriched pairs. Domain-associated and cell-type-associated gene expression was evaluated using one-sided Mann–

Whitney U tests, with Bonferroni correction across 17,447 genes for each group: $P_{\text{adj}} = \min(17{,}447P, 1)$. Gene-expression effects were summarized as mean-expression contrasts, $\Delta = \overline{x}_{\text{in}} - \overline{x}_{\text{out}}$, rather than log-fold ratios.

**Cellular composition across recovered domains.** Domains 1, 3, 5, and 6 were associated with N10, Astro1, OEC4, and N15, respectively, with mean predicted proportions of 87.4%, 51.1%, 38.6%, and 46.0%. All four associations showed significant domain enrichment ($q < 10^{-39}$). Additional profiles included N14 enrichment in domain 4, N16 contributions in domain 3, and multiple olfactory ensheathing populations in domain 5. Mes1 accounted for 84.2% of the mean composition in domain 8, whereas OEC3 accounted for 84.5% in domain 9. Domain 2 included enriched Astro3, RBCs, and OPC populations, while domain 7 combined Mono, N5, OEC2, and Mes1, illustrating the coexistence of concentrated and mixed regional compositions.

**Domain-associated transcriptional programs.** Gene-level analysis identified broader programs beyond the four illustrated markers. Examples included *Cck*, *Olfm1*, and *Cdhr1* in domain 4; *Fmod*, *Slc13a4*, and *Aldh1a2* in domain 8; and *Ptgds*, the highest-ranked marker in domain 9. Domain 7 included *H2-Eb1*, *Plekha4*, and *Fabp7*, whereas domain 2 showed enrichment of *mt-Co1*, *mt-Co2*, and *mt-Co3*. Shared reference-supported markers required adjusted $P < 0.05$, a reported enrichment effect $> 0.5$, and rank $\leq 50$ in both predicted- and reference-domain results. This comparison yielded 169 shared domain–gene entries across domains 1–8, averaging 21.1 per domain (range: 10–32). The four representative associations in Table S3 satisfied these criteria and showed positive gene-expression contrasts in both domain and cell-type-associated comparisons. For spatial visualization, expression was min–max scaled separately for each gene across spots to 0–1.

Table S3: **Representative domain–cell-type–gene associations.** Mean fraction denotes the average predicted proportion of the indicated cell type within its domain. $\Delta_{\text{dom}}$ and $\Delta_{\text{ct}}$ compare mean gene expression within the domain or cell-type-associated spot group against the remaining spots, respectively. Corresponding gene-test $P$ values are Bonferroni-adjusted.

| Association | Mean fraction | $\Delta_{\text{dom}}$ | $P_{\text{adj,dom}}$ | $\Delta_{\text{ct}}$ | $P_{\text{adj,ct}}$ |
| --- | --- | --- | --- | --- | --- |
| D1–N10–*Pcp4* | 0.874 | 1.618 | $6.25 \times 10^{-140}$ | 1.657 | $1.57 \times 10^{-141}$ |
| D3–Astro1–*Lcat* | 0.511 | 1.191 | $7.55 \times 10^{-45}$ | 1.317 | $4.01 \times 10^{-25}$ |
| D5–OEC4–*Aqp1* | 0.386 | 1.579 | $1.23 \times 10^{-45}$ | 1.800 | $5.62 \times 10^{-25}$ |
| D6–N15–*Shisa3* | 0.460 | 1.926 | $3.55 \times 10^{-53}$ | 1.778 | $6.01 \times 10^{-28}$ |

**Cell-type-associated marker network.** The network retained up to five highest-ranked qualifying genes per cell type, requiring Bonferroni-adjusted $P < 0.05$, expression contrast $\Delta > 0.25$, and a positive-expression fraction difference $> 0.05$ between the corresponding group and the remaining spots. The resulting network contained 167 associations, 161 unique genes, and 34 cell types spanning 10 broad cellular families. Additional associations included *Slc6a11/Bcan* for Astro1, *Trh/Th* for N16, *Gjc2/Hapln2* for MyOligo, and *H2-Aa/H2-Eb1/H2-Ab1* for Mono. Six genes occurred in multiple selected marker sets: *Aqp1*, *Cdhr1*,

*Fabp7*, *Gm2447*, *Ptn*, and *Slc17a7*. Shared-marker status indicates overlap among displayed associations, not exclusive biological specificity. Edge widths and labels represent expression contrasts, while opacity encodes adjusted significance.

**Supplementary data.** The complete 342 domain–cell-type comparisons are provided in `Supplementary_File_S2.csv`. The 167 displayed gene–cell-type associations, including group sizes, expression contrasts, positive-expression fractions, adjusted $P$ values, ranks, and shared-marker indicators, are provided in `Supplementary_File_S3.csv`.
